# CATIG: a web server for context-aware CRISPR guide RNA library design

**DOI:** 10.64898/2026.12.28.777063

**Authors:** Xinning Guo, Qiantong Liang, Yongjiang Luo, Fang Lu, Yi Wang, Qing Rex Lyu

## Abstract

Perturb-seq links predefined genetic perturbations to cellular transcriptomic responses, providing training data for artificial intelligence virtual cell (AIVC) models. Reliable perturbation data depend on well-designed sgRNA libraries. CRISPR interference (CRISPRi) and activation (CRISPRa) libraries are often designed relative to reference transcription start sites (TSSs), although promoter usage varies across cell types. A guide near a reference TSS may therefore lie far from the promoter used in the cells under study. We developed CATIG, a web server that uses FANTOM5 promoter activity profiles from 1,112 human and 643 mouse contexts to select TSSs for guide RNA library design. Users can select a cell or tissue context or provide their own TSS coordinates. CATIG reports the evidence supporting each selected TSS, predicted guide specificity and reasons for incomplete gene coverage. Across four CRISPRi design tasks comprising 4,000 gene-context pairs, CATIG returned at least one guide for 89.2% of pairs and all four requested guides for 57.4%. In a retrospective analysis of three published CRISPRi screens, guide placement outside CAGE-supported TSS windows was associated with lower target-gene repression. CATIG is freely available without registration at https://catig.cc.

**GRAPHICAL ABSTRACT:** 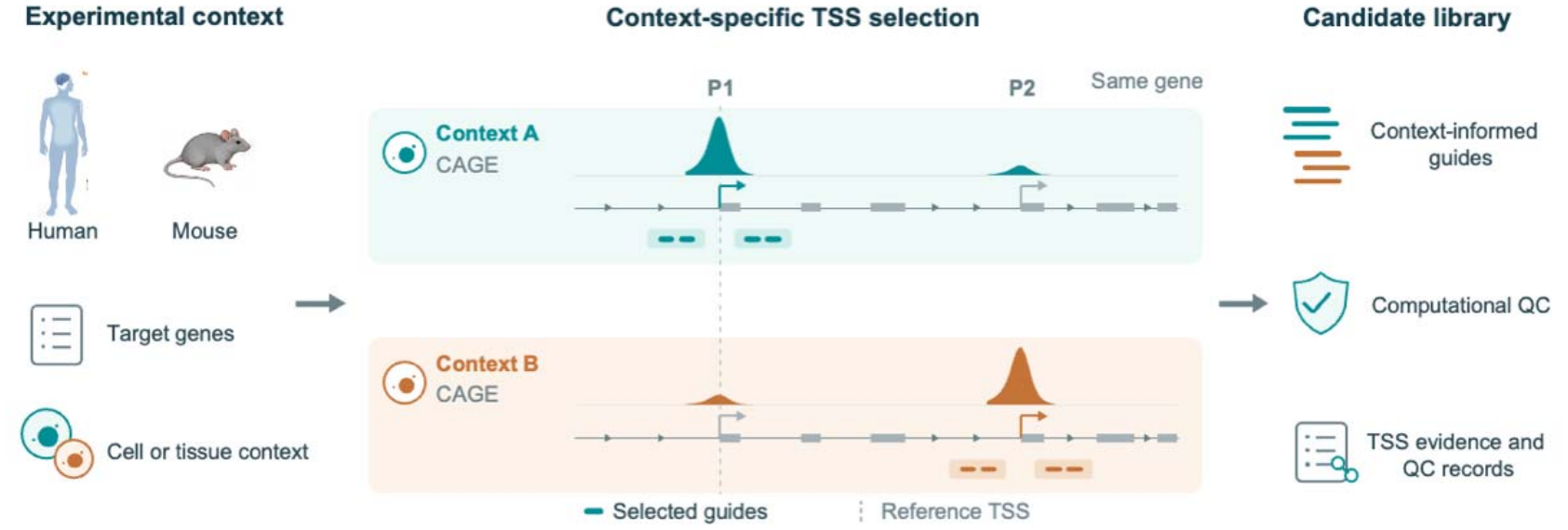

## INTRODUCTION

Perturb-seq combines pooled genetic perturbations with single-cell RNA sequencing to measure transcriptional responses at scale (1). In CRISPR interference (CRISPRi) and activation (CRISPRa) screens, guide activity depends in part on the distance between the guide and the transcription start site (TSS) (2–4). Many genes use different promoters in different cell types and tissues (5). Consequently, guides designed around a reference TSS may lie far from the promoter used in the cells being screened.

Existing approaches differ in how they define the TSS used for guide design. CHOPCHOP relies on transcript annotations (6), whereas the CRISPick-based Katsano library supplements canonical TSSs with frequently used alternative TSSs identified from FANTOM5 profiles averaged across cell types (7). The crisprVerse framework supports CAGE-based TSS annotations (8), and CRISPRware can incorporate transcript expression or chromatin accessibility data supplied by the user (9). The mouse CRISPRa library Partita combines multiple TSS resources to extend promoter coverage (10). Reference annotations and pooled activity profiles, however, do not necessarily identify the promoter used in a particular experimental setting. Incorporating cell-specific evidence can also require users to obtain and process additional datasets.

The FANTOM5 project used cap analysis of gene expression (CAGE) to map transcription initiation and quantify promoter activity across human and mouse cells and tissues (5, 11). We developed CATIG (Context-Aware TSS-Informed Guide RNA designer) to make these profiles directly available for CRISPRi/a library design. Users select a cell or tissue context and a set of target genes without having to process promoter activity data themselves. CATIG identifies the promoters supported in that context and reports the evidence underlying each design decision. Here, we examine variation in dominant TSS positions across human contexts, assess the relationship between guide position and repression in published CRISPRi screens, and evaluate guide coverage in four library-scale design tasks.

## MATERIALS AND METHODS

### Server implementation and reference data

CATIG comprises a Vue 3 and TypeScript web client, a Python-based FastAPI service and an asynchronous worker. SQLite stores task metadata and indexes the results of individual jobs. The three components are deployed in separate Docker containers behind Nginx. Each job retains the submitted parameters, algorithm version and reference-data snapshot. A run manifest records checksums for the reference resources and output files.

Promoter activity profiles were obtained from the combined phase 1 and 2 FANTOM5 CAGE datasets (5, 11, 12). Libraries were grouped by their annotated cell type, tissue and experimental condition. The resulting catalog comprises 1,112 human and 643 mouse contexts, including primary cells, cell lines, tissues and treatment conditions.

### Target definition and candidate generation

CATIG resolves gene identifiers against species-specific annotations for human GRCh38 (hg38) or mouse GRCm38 (mm10) and excludes genes encoded by the mitochondrial genome. For CRISPRi/a, a FANTOM5 CAGE peak is eligible if it maps uniquely to the task assembly, its median activity meets the specified threshold, and the required fraction of matched samples reaches that same threshold. The defaults are 1 tag per million (TPM) and a detection fraction of 0.5. The dominant active TSS is selected by median activity, with ties resolved by mean activity and then peak identifier. The all-active-TSS policy retains all eligible peaks.

When enabled by the user, annotation fallback is restricted to genes without FANTOM5 annotation. A gene with annotated peaks that fail the activity criteria is reported as having no eligible active TSS. Insufficient guide coverage does not trigger annotation fallback. CATIG uses MANE Select followed by the GENCODE canonical transcript for human genes (13, 14), and RefSeq Select followed by the Ensembl canonical transcript for mouse genes (15, 16). The fallback record includes the transcript identifier, annotation source and release, and TSS coordinate and strand. If users supply TSS coordinates in BED6 format, CATIG defines the targeting windows from those coordinates.

CATIG enumerates 20-nt spacers adjacent to an NGG PAM on either strand. For CRISPRi/a, guide position is measured from the selected TSS to the spacer midpoint in the direction of transcription (2, 3). The standard, ideal and rescue windows are -50 to +300, +50 to +100 and -100 to +350 bp for CRISPRi, and -400 to -50, -350 to -100 and -500 to -50 bp for CRISPRa, respectively.

For CRISPR-KO, CATIG defines target regions from GENCODE CDS annotations (14), using either all protein-coding transcripts with annotated CDS or the transcript with the longest CDS. Each protospacer must lie entirely within a single CDS segment of at least one selected transcript. CATIG calculates the relative cut-site position along the concatenated CDS in transcriptional orientation and takes the median across covered transcripts. Before specificity assessment, candidates are prioritized by CDS region in the order early (≤35%), middle (>35% and ≤65%) and late (>65%). The optional terminal-exon filter excludes candidates targeting the last coding exon in every transcript they cover.

### Guide quality control and library selection

Sequence filters retain spacers with 30-75% GC content and exclude those containing TTTT, homopolymers of at least five bases, or GGTCTC, CGTCTC or their reverse complements. Sequence quality combines GC balance and dinucleotide diversity. The CRISPRi/a local score weights TSS-relative position, sequence quality and log-scaled median CAGE activity by 0.50, 0.35 and 0.15, respectively. The position score is maximal within the ideal window and decreases toward the rescue-window boundaries. The CRISPR-KO local score weights sequence quality, selected-transcript coverage and proximity to the CDS start by 0.45, 0.35 and 0.20, respectively. The weights were predefined to reflect the relative priorities assigned to each design criterion. For CRISPRi/a, greater weight was assigned to guide position relative to the selected TSS, given the positional dependence of transcriptional repression and activation. The remaining components account for sequence composition and promoter activity. These weights are heuristic and were not derived from a fitted model of guide efficacy.

Specificity assessment uses a fixed pool of up to 40 candidates per gene. For CRISPRi/a, CATIG deduplicates spacers within each gene and uses TSS-specific 20-bp bins anchored at the lower boundary of the standard window. Standard-window candidates enter the pool before rescue candidates. Each pass admits at most one candidate per bin per round, with a limit of two candidates per bin across both passes.

CRISPRitz (17) searches the reference genome for hits with up to three mismatches, excluding bulges and population variants. For each metric, the highest site-level score among exact matches, if present, is subtracted from the sum of site scores. Guide-level specificity is calculated as 100/(1+R), where R is the adjusted CFD sum or the adjusted MIT sum divided by 100 (18–20). Guides pass specificity QC if they have exactly one perfect genomic match and both specificity scores are at least 50. Counts and score calculations use the full set of reported hits. The off-target summary retains up to 10 mismatched hits ranked by site-level CFD score.

The final score weights the local score and CFD specificity divided by 100 by 0.75 and 0.25, respectively. The composite score is used to rank candidates within a design task and is not a calibrated estimate of perturbation efficiency. Ties are resolved by CFD specificity, MIT specificity, within-bin rank, candidate-pool rank, spacer sequence and candidate ID. For CRISPRi/a, final selection prioritizes unrepresented position bins before revisiting represented bins to fill remaining quotas. Across genes, CATIG prioritizes those with fewer selected guides, then those with fewer viable candidates. Selected spacers must be unique across the library, and nominal SpCas9 cut sites must be at least 20 bp apart within a gene on the same contig. For CRISPRi/a, overlaps with other genes’ TSS targeting windows are annotated after selection for selected and backup guides. The candidate audit records QC status and selection outcome as separate fields and retains the reasons for exclusion. Exported genomic intervals are 0-based and half-open.

### Analysis of dominant TSS variation across human contexts

We identified the dominant CAGE peak for each gene across 1,112 human contexts using the activity criteria described above. For genes with an eligible peak in at least two contexts, maximum TSS separation was defined as the difference between the largest and smallest selected genomic coordinates. For the heatmap, we calculated the strand-oriented displacement of each dominant TSS from the most frequently selected coordinate for that gene and displayed it on a signed logarithmic scale. Rows and columns were ordered by hierarchical clustering. Criteria for gene and context selection and details of the clustering procedure are provided in **Supplementary Methods**.

At four representative loci, we compared dominant TSS positions and median CAGE activity between pairs of cell contexts. We also measured the distance from each dominant TSS to the corresponding MANE Select TSS on GRCh38 (13). For each gene-context pair, we requested four CRISPRi guides using the dominant active TSS policy and default activity thresholds, with annotation fallback disabled. We quantified overlap between the standard targeting windows and compared the selected guide sets by spacer sequence. The Jaccard index was calculated as the number of shared spacers divided by the total number of distinct spacers in the two sets.

### Reanalysis of published CRISPRi Perturb-seq screens

We reanalyzed published dual-guide CRISPRi Perturb-seq screens in K562 and RPE1 cells from Replogle et al. (21) and in HepG2 and Jurkat cells from Nadig et al. (22). Positional coverage was assessed at the level of distinct guide-gene associations, whereas repression was evaluated at the construct level and compared within genes. We defined positional coverage as the fraction of evaluable guide-gene associations whose mapped spacer midpoint fell within a strand-oriented window of -50 to +300 bp around any supported start site of the assigned gene. Start sites were supported by FANTOM5 CAGE data in K562, HepG2 and Jurkat and by PacBio/SQANTI3 transcript annotations in the exploratory RPE1 analysis (23, 24). We estimated target-gene repression relative to GEM-matched non-targeting controls and compared constructs with both guides outside the supported windows (2 out) with those with both guides inside (0 out). Eligibility criteria, quality control and statistical procedures are described in **Supplementary Methods**.

### Evaluation of guide coverage in CRISPRi libraries

We evaluated CRISPRi library design across four human cell contexts: two cancer cell lines, OS-RC-2 (renal cell carcinoma) and MEG-01 (megakaryoblastic leukemia), and two primary cell types, pulmonary artery smooth muscle cells (PASMCs) and liver sinusoidal endothelial cells (LSECs). Within each context, we independently sampled 1,000 expressed genes across expression tertiles, yielding 3,460 distinct genes across the four tasks. All tasks used the same TSS selection policy, activity thresholds and annotation fallback settings. Details of expression quantification, gene sampling and TSS selection are provided in **Supplementary Methods**. Each task requested four guides per gene, and the guide return rate was calculated as the number of selected guides divided by the 4,000 requested. Gene-context entries were classified as having no eligible TSS, an eligible TSS with no selected guides, one to three selected guides, or four selected guides. For entries without an eligible TSS, we tabulated the recorded reasons across tasks. Each enumerated candidate record was assigned to one of five outcomes: failed sequence filters, outside the specificity assessment pool, failed specificity filters, passed specificity filters but was not selected, or selected.

### Statistical Analyses

CAGE activity was summarized as the median TPM across matched samples. Variation in dominant TSS positions, positional coverage and library design outcomes were summarized using counts and proportions. For the retrospective analysis of published CRISPRi screens, we averaged repression estimates across eligible constructs within each guide-position category for each gene. Only genes represented in both categories were included in paired comparisons (K562, n = 43; HepG2, n = 9; Jurkat, n = 27; RPE1, n = 22). We calculated the mean within-gene difference in repression (2 out minus 0 out) in percentage points, assigning equal weight to each gene. The 95% confidence intervals were derived from the 2.5th and 97.5th percentiles of 10,000 bootstrap resamples of paired genes within each screen. The HepG2 comparison was considered descriptive owing to the small number of paired genes. All analyses were performed separately for each screen.

## RESULTS

### CATIG workflow and interactive library design

Users submit a gene list and specify the organism, perturbation mode and number of guides per gene (Figure 1). For CRISPRi/a, they can select a FANTOM5 context or provide their own TSS coordinates. For CRISPR-KO, target regions are defined from coding sequence annotations. Before submission, CATIG displays the resolved gene identifiers and flags genes without suitable target annotations.

**Figure 1.**
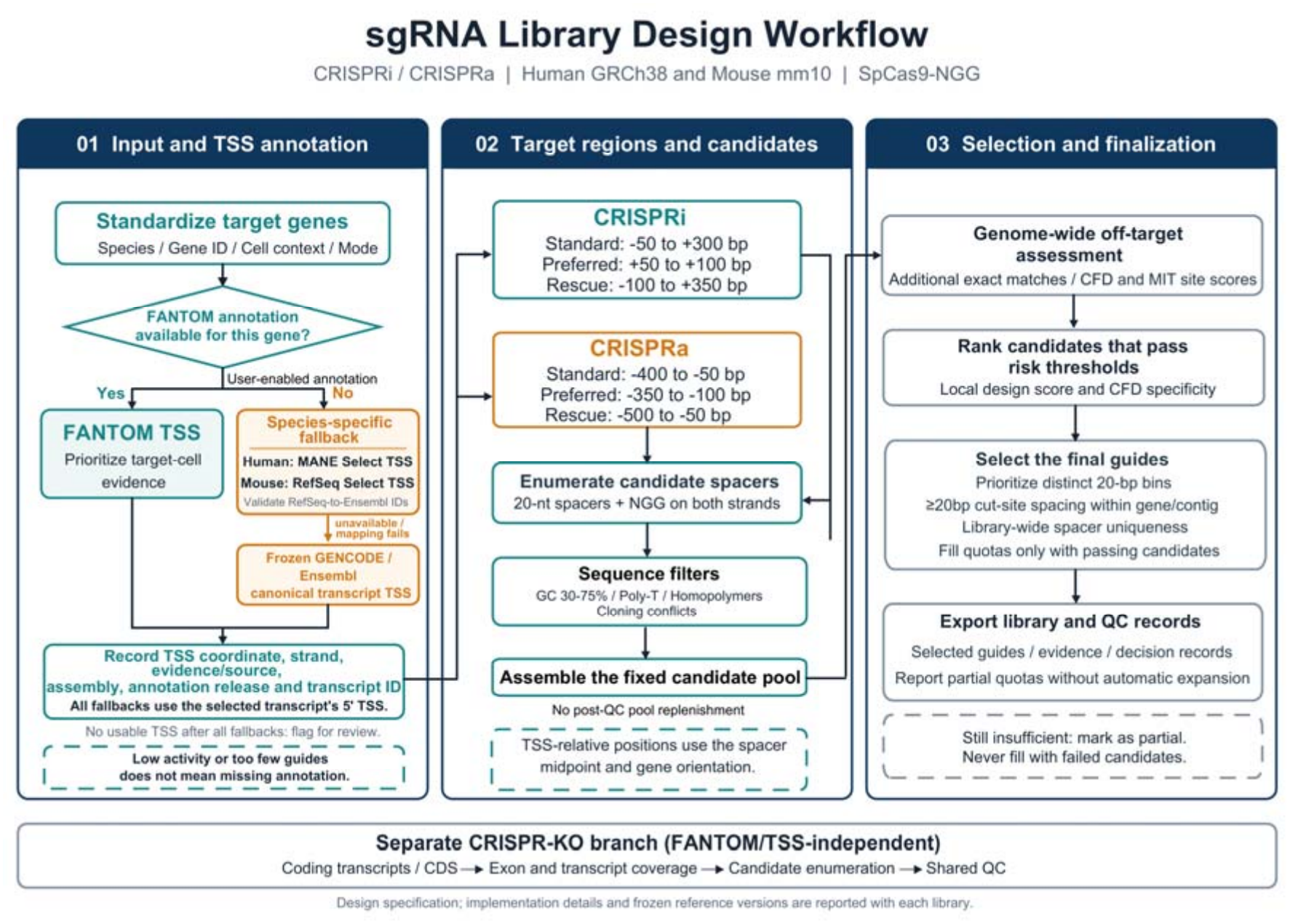
CATIG workflow for sgRNA library design. CATIG supports SpCas9-NGG guide design for human GRCh38 and mouse GRCm38. For CRISPRi/a, transcription start sites (TSSs) are selected using FANTOM5 CAGE activity in the specified cell or tissue context. When enabled, annotation fallback applies only to genes lacking FANTOM5 annotation. The fallback uses the 5′ end of the selected transcript. Candidates are generated within mode-specific targeting windows, filtered by sequence composition and grouped into 20-bp positional bins to assemble a fixed pool for genome-wide specificity assessment. Candidates passing specificity filters are ranked by local design score and CFD specificity. Final selection prioritizes distinct positional bins and enforces a minimum cut-site spacing of 20 bp within each gene and spacer uniqueness across the library. Unmet quotas are reported without replenishing the candidate pool. CRISPR-KO uses annotated coding sequences independently of FANTOM5 and shares the sequence and specificity filters. **Alt text:** A flowchart shows how CATIG selects context-specific transcription start sites or coding regions, filters and ranks candidate guides, and assembles a library subject to spacing and spacer uniqueness constraints.

The results page summarizes guide coverage for each gene and links the selected guides to their supporting annotations and quality-control records. Users can inspect candidate positions, review predicted off-target sites and distinguish candidates that failed specificity criteria from those that were not assessed or were excluded during final selection. The downloadable archive includes the submitted parameters, candidate-level decisions and a record of the resources used for the analysis.

We illustrate the workflow with a CRISPRi design for GATA4 in human cardiac fibroblasts (Figure 2A). The selected TSS had a median CAGE activity of 35.32 TPM and was detected in all six matched samples (Figure 2B). Of 95 enumerated candidates, 34 underwent specificity assessment and four passed the specificity criteria. Two were excluded because of spacing conflicts, leaving two of the six requested guides (Figure 2C). Their midpoints were 77 and 323 bp downstream of the selected TSS. The expanded record for the first guide reports its genomic coordinates, specificity scores and two predicted off-target sites (Figure 2D).

**Figure 2.**
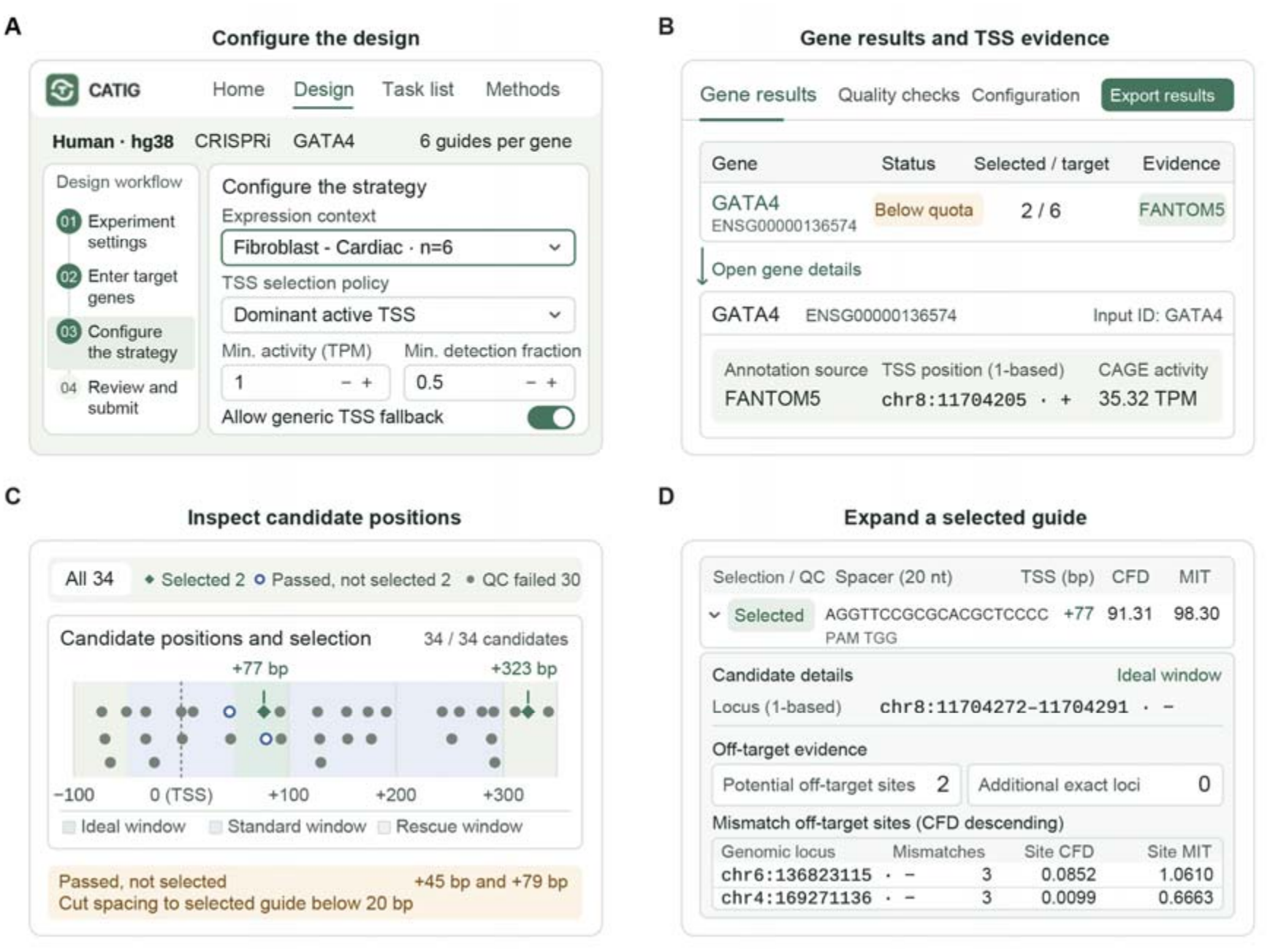
CRISPRi guide design for GATA4 in human cardiac fibroblasts. (A) Design settings for the Fibroblast-Cardiac context on GRCh38 (hg38). Six guides were requested using the dominant active TSS policy, a minimum CAGE activity of 1 tag per million (TPM) and a minimum detection fraction of 0.5. Annotation fallback was enabled. (B) Gene-level results showing the selected FANTOM5 TSS (chr8:11,704,205, plus strand), its median CAGE activity of 35.32 TPM and the two selected guides. The selected peak met the activity threshold in all six matched samples. (C) Positions and selection outcomes of the 34 candidates assessed for specificity among 95 enumerated candidates. Green diamonds indicate selected guides, open blue circles indicate candidates that passed specificity filters but were excluded because of spacing conflicts, and gray circles indicate candidates that failed specificity filters. Shading distinguishes the ideal, standard and rescue windows. Positions are measured from the selected TSS to the spacer midpoint in the direction of transcription. (D) Expanded record for the guide at +77 bp, showing CFD and MIT specificity scores of 91.31 and 98.30, respectively, and two predicted off-target sites, each with three mismatches. Genomic positions displayed in the interface are 1-based; exported genomic intervals are 0-based and half-open. **Alt text:** Four interface panels show the design settings, promoter evidence, candidate positions and off-target predictions for GATA4. Two of six requested guides were selected, at +77 and +323 bp relative to the active TSS.

### Variation in dominant TSS positions across human contexts

Of the 16,698 genes with an eligible dominant TSS in at least two human contexts, 11,024 (66.0%) had more than one dominant TSS coordinate across contexts. The maximum separation was at least 300 bp for 6,029 genes (36.1%) and at least 1 kb for 4,299 genes (25.7%; Figure 3A). Among 1,712 genes with recurrent shifts of at least 300 bp, the direction and magnitude of TSS displacement varied across the 140 contexts retained for visualization (Figure 3B and Supplementary Figure S1).

**Figure 3.**
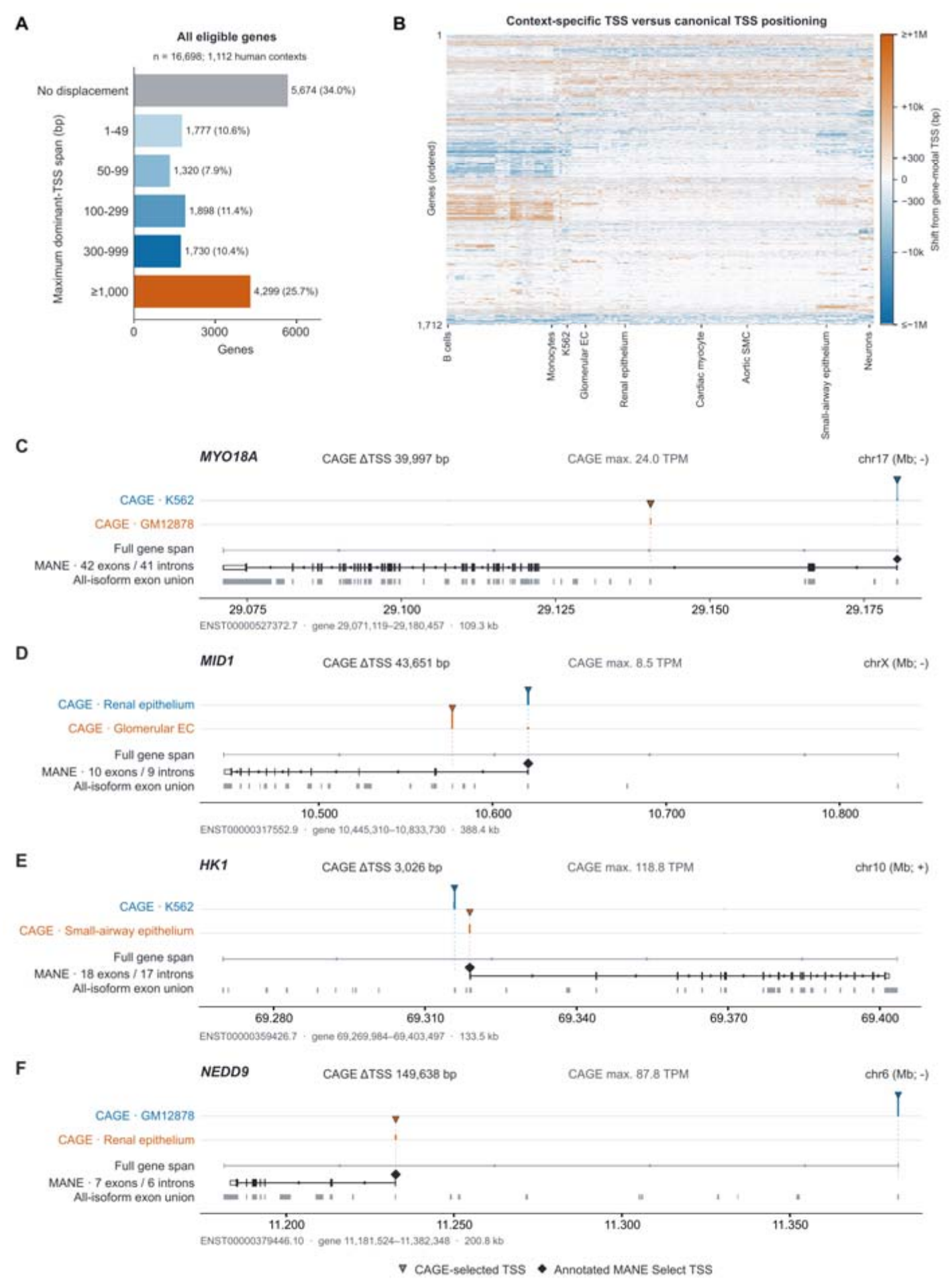
Variation in dominant TSS positions across human contexts. (A) Distribution of the maximum separation between dominant CAGE-defined TSSs across 1,112 human contexts. The analysis included 16,698 genes with an eligible dominant TSS in at least two contexts. For each gene, separation was calculated as the difference between the largest and smallest selected genomic coordinates. (B) Heatmap of dominant TSS positions for 1,712 genes across 140 contexts. Displacements are measured relative to the most frequently selected TSS coordinate (labeled “canonical TSS”) for each gene and oriented by transcriptional strand. Blue and orange indicate upstream and downstream shifts, respectively, on a signed logarithmic scale. Gray indicates insufficient evidence for a dominant TSS. Genes and contexts are ordered by hierarchical clustering. (C-F) CAGE activity and gene structure at the MYO18A (C), MID1 (D), HK1 (E) and NEDD9 (F) loci. Peak heights represent median CAGE activity across matched libraries. Inverted triangles mark the dominant CAGE-defined TSS in each context, and black diamonds mark the MANE Select TSS. ΔTSS denotes the absolute distance between the two context-specific TSSs. Gene models are from GENCODE v50 on GRCh38. The lower tracks show the MANE Select transcript and the union of exons across annotated isoforms. Corresponding TSS coordinates, CAGE activity and guide selection outcomes are provided in Supplementary Table S1A and B. **Alt text:** A bar chart shows that dominant transcription start sites differ by at least 300 bp across cell and tissue contexts for 36.1% of 16,698 genes. A heatmap illustrates these shifts across 140 human contexts. Four genomic examples show how the dominant CAGE-defined start site varies between cell types relative to the MANE Select annotation.

Four loci illustrate how differences in promoter usage affect guide selection (Figure 3C-F). The dominant TSSs differed between contexts by 39,997 bp for MYO18A, 43,651 bp for MID1, 3,026 bp for HK1 and 149,638 bp for NEDD9 (Supplementary Table S1A). For MID1, distinct promoters were dominant in renal epithelial and renal glomerular endothelial cells, with median CAGE activities of 5.85 and 8.51 TPM, respectively.

At all four loci, the standard CRISPRi targeting windows did not overlap between contexts. CATIG returned 20 of the 32 requested guides, with at least one guide for each of the eight gene-context combinations. No selected spacer was shared between the two contexts for any gene (Supplementary Table S1B).

### Guide position and target-gene repression in published CRISPRi screens

We next examined whether guide position relative to supported TSSs was associated with target-gene repression in published CRISPRi screens (21, 22). Among evaluable guide-gene associations, 400 of 3,772 (10.6%) in K562, 480 of 4,325 (11.1%) in HepG2 and 502 of 4,316 (11.6%) in Jurkat fell outside all CAGE-supported windows for the assigned gene (Figure 4A-C). In RPE1, 385 of 2,412 associations (16.0%) fell outside windows defined by candidate transcript 5′ boundaries (Figure 4D).

**Figure 4.**
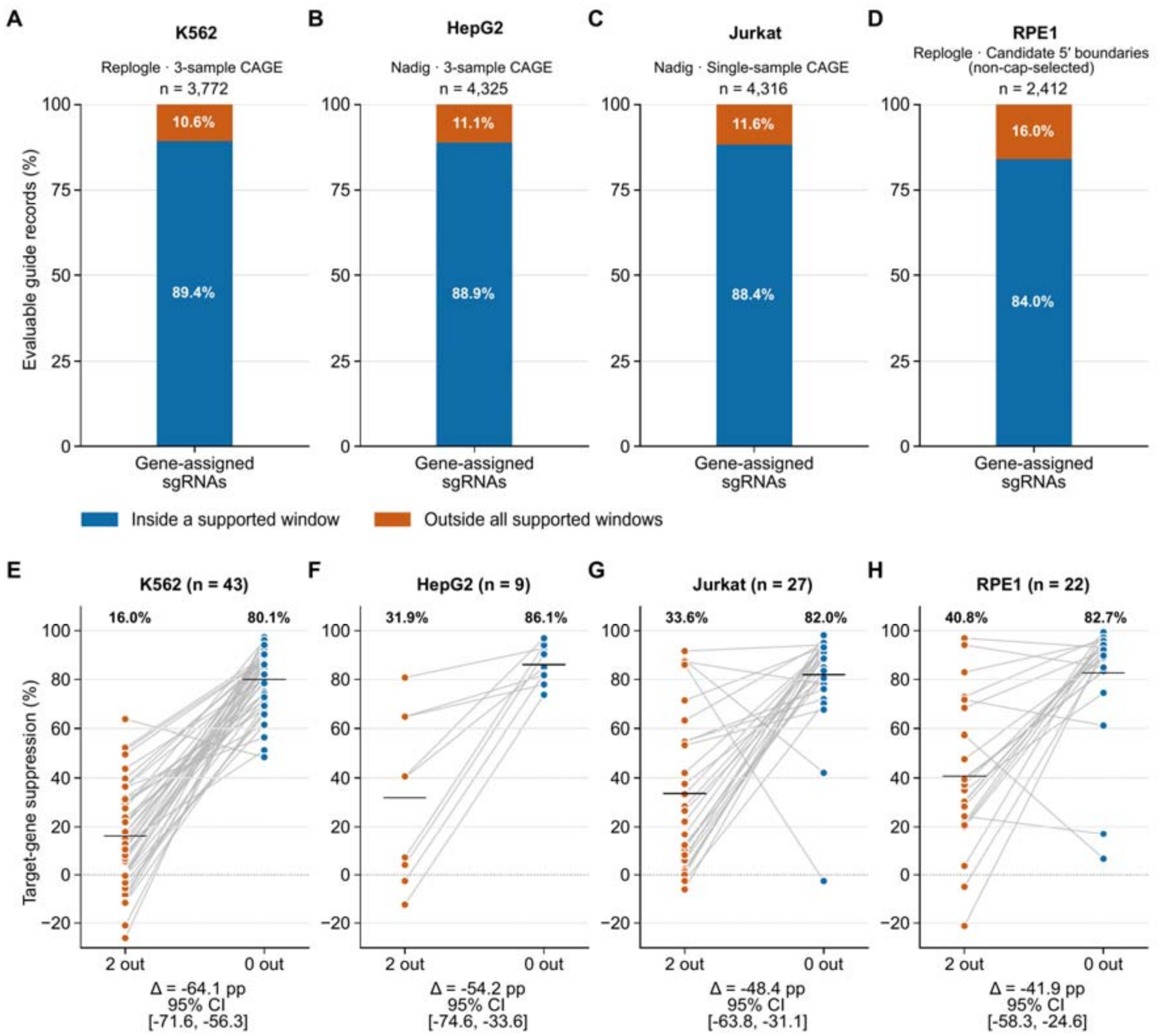
Guide position and target-gene repression in published CRISPRi screens. (A-D) Positional coverage of guides in the K562 (A), HepG2 (B), Jurkat (C) and RPE1 (D) dual-guide CRISPRi screens. K562 and RPE1 data were obtained from Replogle et al. and HepG2 and Jurkat data from Nadig et al. Blue indicates guides whose spacer midpoints fell within at least one strand-oriented window extending from −50 to +300 bp relative to a supported start site of the assigned gene. Orange indicates guides outside all such windows. Each distinct guide-gene association was counted once per screen, and n denotes the number of evaluable associations. K562 and HepG2 each used three FANTOM5 CAGE samples, whereas Jurkat used one. The exploratory RPE1 analysis used candidate transcript 5′ boundaries derived from non-cap-selected PacBio data and SQANTI3 annotations. (E-H) Within-gene comparisons of target-gene repression in the same four screens. Both guides fell outside all supported windows in the 2-out category (orange), whereas each guide fell within at least one supported window in the 0-out category (blue). Repression was calculated relative to GEM-matched non-targeting controls. Gray lines connect category means for the same gene, and black horizontal lines indicate means across paired genes. Here, n denotes the number of paired genes. Δ represents the mean within-gene difference (2 out minus 0 out) in percentage points (pp). The 95% confidence intervals were estimated from 10,000 gene-level bootstrap resamples. The HepG2 comparison was descriptive owing to the small number of paired genes (n=9). The standard deviations of the within-gene differences were 26.4, 33.6, 45.3 and 41.3 percentage points for K562, HepG2, Jurkat and RPE1, respectively. **Alt text:** Stacked bar charts and paired plots show that constructs with both guides outside supported transcription start site windows exhibited weaker mean repression across four published screens.

We compared dual-guide constructs targeting the same gene with both guides outside the supported windows (2 out) or both within supported windows (0 out). In K562, mean repression was 16.0% for 2-out constructs and 80.1% for 0-out constructs across 43 paired genes, corresponding to a mean difference of -64.1 percentage points (95% CI, -71.6 to - 56.3; Figure 4E). The corresponding differences were -54.2 percentage points in HepG2 (9 genes; 95% CI, -74.6 to -33.6) and -48.4 percentage points in Jurkat (27 genes; 95% CI, -63.8 to -31.1; Figure 4F and G). The exploratory RPE1 analysis showed a similar pattern (22 genes; -41.9 percentage points; 95% CI, -58.3 to -24.6; Figure 4H).

### Guide coverage and reasons for incomplete libraries

We evaluated CATIG in four CRISPRi design tasks, each comprising 1,000 genes sampled independently from the corresponding expression context. Across the four tasks, CATIG returned 12,142 of 16,000 requested guides (75.9%; Supplementary Figure S2A). Of the 4,000 gene-context entries, 3,566 (89.2%) received at least one guide and 2,297 (57.4%) received all four requested guides (Supplementary Figure S2B).

Of the 434 entries without a selected guide, 245 lacked an eligible TSS and 189 had an eligible TSS but no guide meeting all selection requirements. Among the former, 201 failed the CAGE activity criteria, 26 lacked a FANTOM5 peak and 18 had ambiguous peak-to-gene assignments (Supplementary Figure S2C).

Across the 417,043 candidate records, 169,148 failed sequence filters, 125,123 were not included in the specificity assessment pool and 98,951 failed specificity criteria. A further 11,679 passed specificity assessment but were not selected for the final libraries (Supplementary Figure S2D).

## DISCUSSION

The choice of a reference TSS can substantially alter the genomic region considered for CRISPRi/a guide design. Across the human FANTOM5 contexts analyzed here, more than one-third of genes with an eligible TSS in at least two contexts had dominant TSSs separated by 300 bp or more. At the four representative loci, changing the cell context resulted in entirely distinct sets of selected guides for the same gene. The retrospective analysis of published CRISPRi screens further revealed an association between guide position relative to supported TSSs and target-gene repression. These findings provide a biological rationale for considering context-specific promoter usage in library design.

Several approaches already incorporate alternative TSSs or experimental evidence into guide design (7–10). CATIG differs in allowing users to select a cell or tissue context directly from a curated collection of promoter activity profiles. This is particularly useful when matched transcriptional profiling data are unavailable. The accompanying TSS and candidate records also distinguish genes with insufficient promoter evidence from those for which a TSS was identified but too few guides met the selection criteria. In our four library-scale evaluations, these two circumstances accounted for 245 and 189 of the 434 gene-context entries without a selected guide, respectively.

The relevance of context-specific TSS selection depends on how closely FANTOM5 samples match the experimental model. Bulk tissue profiles may mask cell-type-specific promoter usage, whereas single-donor profiles may not capture interindividual variation (5, 25). Annotation-based fallback provides a reference coordinate but does not establish promoter activity in the target cells. Users with more closely matched data can instead supply their own TSS coordinates.

Our retrospective analysis examined previously published CRISPRi libraries rather than guides generated by CATIG. It also considered all supported start sites, whereas the default design policy selects the dominant active TSS. The observed associations therefore do not establish that CATIG improves repression relative to alternative design strategies. Direct comparisons of libraries designed for the same genes in matched cellular contexts will be needed to assess this question. As Perturb-seq datasets are increasingly used to train models of cellular responses (26, 27), documenting the promoter context and predicted properties of each guide may also facilitate interpretation of variation in perturbation outcomes across datasets.

## ACKNOWLEDGEMENTS

The authors used OpenAI’s ChatGPT GPT-6.1 to assist with manuscript language editing, website development, code generation, online resource downloading and data analysis. The authors directed, reviewed and verified all AI-generated output and take full responsibility for the content of this article.

## AUTHOR CONTRIBUTIONS

Xinning Guo: Conceptualization, Formal analysis, Software, Writing—original draft. Qiantong Liang: Formal analysis, Software. Yongjiang Luo: Software. Fang Lu: Software. Yi Wang: Supervision, Writing—review & editing. Qing Rex Lyu: Conceptualization, Funding acquisition, Supervision, Writing—review & editing.

## SUPPLEMENTARY DATA

Supplementary Data are available at NAR Online.

## DATA AVAILABILITY

CATIG is freely accessible for non-commercial use without registration at https://catig.cc. The source code is available at https://github.com/qlyu1/CATIG.

