## Supplementary material for "CATIG: a web server for context-aware CRISPR guide RNA library design": Supplmentary Data

**SUPPLEMENTARY METHODS**

**Analysis of dominant TSS variation across human contexts**

We applied a name-based filter to exclude contexts labeled as treatments, perturbations, differentiation states, controls or time courses. Of the remaining contexts, 140 had at least three distinct CAGE sample labels. For each gene and context, we displayed the selected peak only if it had the highest or tied-highest TPM among the gene’s peaks in at least two-thirds of the matched libraries. We retained 1,712 genes with at least two TSS coordinates separated by ≥300 bp, each selected in at least three retained contexts. Unsupported entries were shown in gray. For clustering, signed log-transformed displacements were scaled by the maximum absolute value within each gene. We used average linkage with root mean square distances calculated over shared entries, assigning a distance of 2 when fewer than three entries were shared.

**Reanalysis of published CRISPRi Perturb-seq screens**

We analyzed dual-guide constructs observed in the source count datasets. Spacers were evaluable if their 19-nt genomic cores mapped uniquely next to an NGG PAM on the assigned gene’s GRCh38 chromosome and the gene had at least one supported start site. Associations lacking either condition were excluded from the positional denominator. Each full-spacer-gene association was counted once per screen. Constructs were classified by the number of guides outside all supported windows only when both guides were evaluable.

FANTOM5 peaks required finite activity values in all three matched CAGE samples and at least 1 TPM in two or more samples for K562 and HepG2, or at least 1 TPM in the single Jurkat sample. The exploratory RPE1 analysis used observed 5′ boundaries from full-splice-match PacBio isoforms (GSM8146861) (23) within 50 bp of the annotated TSS, with min sample cov ≥ 2, min cov ≥ 5, iso exp ≥ 1 and FL ≥ 1.

Cells had a finite, positive source UMI count, an absolute GEM-group UMI z-score ≤ 3 and a mitochondrial UMI fraction ≤ 0.25. Repression was 100(1-M/E), where M was the summed target-gene expression after normalization to 10,000 source UMIs per cell and E was the sum expected from GEM-matched dual non-targeting controls, weighted by the construct’s cell count in each GEM group. We required at least 20 qualifying controls per contributing GEM group, at least 50 qualifying cells per construct, and at least 100 raw target-gene UMIs across matched controls. Expected expression had to be positive, and finite negative repression estimates were retained. The 95% confidence interval was obtained from the 2.5th and 97.5th percentiles of 10,000 bootstrap resamples of the paired genes within each screen.

**Evaluation of guide coverage in CRISPRi libraries**

We paired one FANTOM5 RNA-seq library with one CAGE library in each context. Gene-level RNA-seq TPM was calculated from exon counts obtained with featureCounts v2.1.1 (28) against GENCODE v19 (14), using the union length of annotated exons. Within each context, we retained genes with RNA-seq TPM ≥1 that mapped uniquely by stable Ensembl gene ID to nuclear protein-coding genes in the CATIG GRCh38 GENCODE v48 catalog. We sampled 333, 333 and 334 genes without replacement from the lower, middle and upper expression tertiles, respectively. The four evaluated_input.tsv files contain the exact input lists, including genes excluded during preflight. All four tasks used the dominant active TSS policy, a minimum CAGE activity of 1 TPM and a minimum detection fraction of 0.5. Annotation fallback was disabled.

*Reference numbers correspond to the reference list in the main article.*

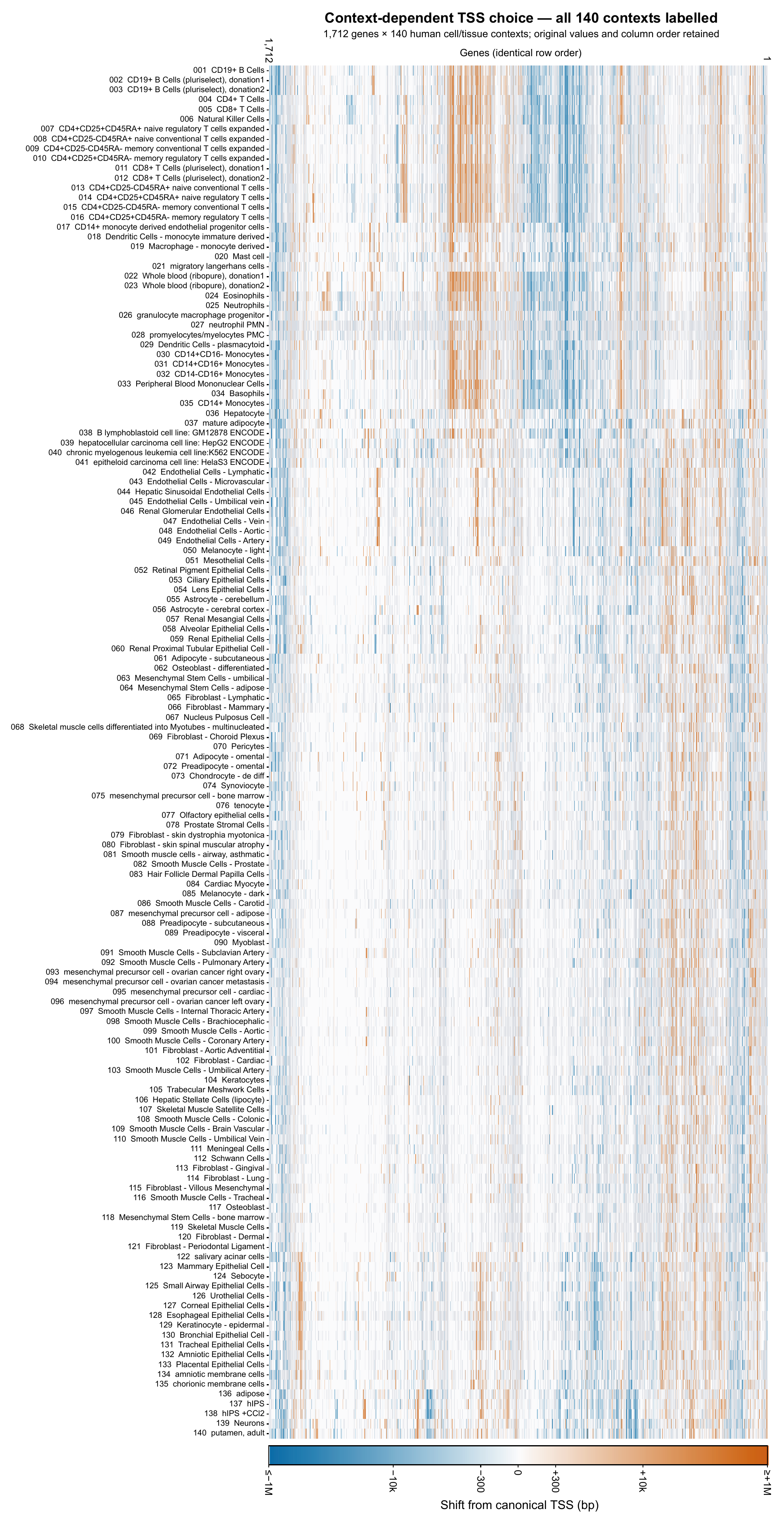

**Supplementary Figure S1. Dominant TSS displacement across 140 human contexts.** Expanded view of the heatmap in Figure 3B, with all 140 human contexts labeled. Rows represent cell or tissue contexts, and columns represent 1,712 genes with recurrent dominant TSS positions separated by at least 300 bp. For each gene, displacement was calculated relative to its most frequently selected TSS coordinate (labeled “canonical TSS”) across the retained contexts and oriented by transcriptional strand. Blue and orange indicate upstream and downstream shifts, respectively, on a signed logarithmic scale. Gray indicates entries without sufficient evidence for a dominant TSS. The underlying data and hierarchical clustering are identical to those in Figure 3B.

**Alt text:** An expanded heatmap shows upstream and downstream shifts in dominant TSS positions for 1,712 genes across 140 labeled human cell and tissue contexts. Gray regions indicate insufficient evidence for a dominant TSS.

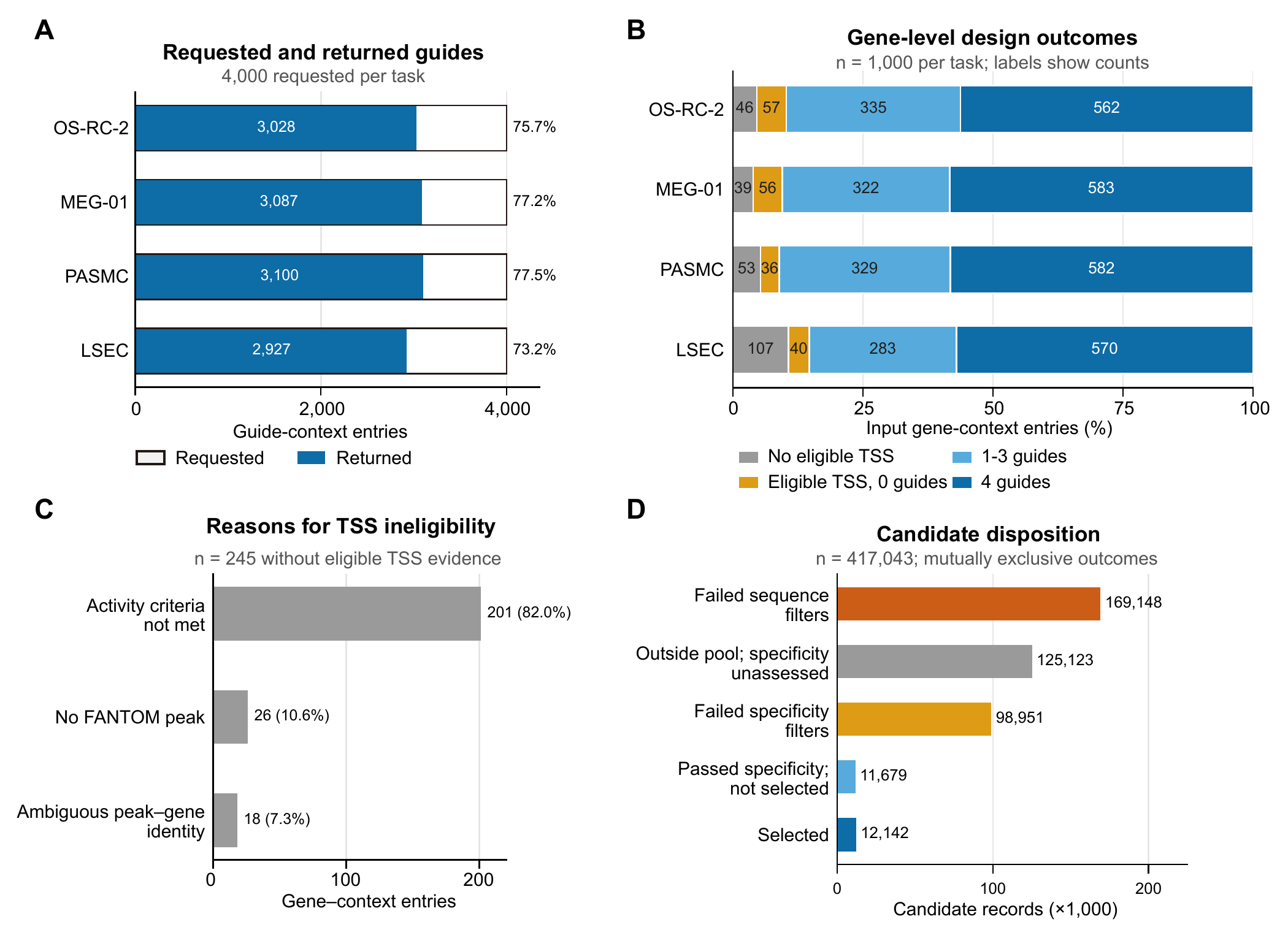

**Supplementary Figure S2. CRISPRi library design outcomes across four human cell contexts.** Each task included 1,000 expressed genes sampled across expression tertiles, with four guides requested per gene. All tasks used the dominant active TSS policy, a minimum CAGE activity of 1 TPM, a minimum detection fraction of 0.5 and no annotation fallback. Each context was represented by one matched RNA-seq and CAGE library pair. (A) Numbers of requested and returned guides. Percentages indicate the proportion of the 4,000 requested guides returned in each task. (B) Mutually exclusive outcomes for all 1,000 input genes per task, including genes excluded during preflight. Segment labels indicate the number of genes in each category. (C) Reasons for the absence of an eligible TSS among 245 gene-context entries pooled across tasks. Percentages are calculated relative to these 245 entries. (D) Mutually exclusive outcomes for 417,043 enumerated candidate records. Candidates outside the fixed pool were not assessed for specificity. Candidates passing specificity filters could remain unselected because of filled quotas, spacing constraints or library-wide spacer uniqueness. Counts refer to candidate records rather than distinct spacer sequences. OS-RC-2 and MEG-01 are renal cell carcinoma and megakaryoblastic leukemia cell lines, respectively. PASMC, pulmonary artery smooth muscle cells; LSEC, liver sinusoidal endothelial cells. Both primary-cell tasks used samples designated donor 3. The analysis describes computational guide coverage without experimental assessment of guide activity.

**Alt text:** Four CRISPRi design tasks returned 12,142 of 16,000 requested guides. Of 4,000 gene-context entries, 3,566 received at least one guide. Additional charts show why TSSs were ineligible and how candidates were filtered or selected.
