## Supplementary Tables for "CATIG: a web server for context-aware CRISPR guide RNA library design"

**Supplementary Table S1A.** Dominant transcription start sites and FANTOM5 CAGE activity at four representative human loci.

| Gene | Context ID | Cell context | Chr. | Strand | TSS position (GRCh38) | Median CAGE activity (TPM) | Detected/total samples | ΔTSS (bp) |
| --- | --- | --- | --- | --- | --- | --- | --- | --- |
| *MYO18A* | A | K562 (ENCODE) | chr17 | − | 29,180,386 | 24.00 | 3/3 | 39,997 |
| *MYO18A* | B | GM12878 (ENCODE) | chr17 | − | 29,140,389 | 8.94 | 3/3 | 39,997 |
| *MID1* | A | Renal epithelial cells | chrX | − | 10,620,568 | 5.85 | 3/3 | 43,651 |
| *MID1* | B | Renal glomerular endothelial cells | chrX | − | 10,576,917 | 8.51 | 4/4 | 43,651 |
| *HK1* | A | K562 (ENCODE) | chr10 | + | 69,315,824 | 118.82 | 3/3 | 3,026 |
| *HK1* | B | Small airway epithelial cells | chr10 | + | 69,318,850 | 58.62 | 3/3 | 3,026 |
| *NEDD9* | A | GM12878 (ENCODE) | chr6 | − | 11,382,306 | 87.84 | 3/3 | 149,638 |
| *NEDD9* | B | Renal epithelial cells | chr6 | − | 11,232,668 | 25.88 | 3/3 | 149,638 |

For each gene, contexts A and B follow the order of the CAGE tracks in Figure 3C–F and correspond to the same contexts in Supplementary Table S1B. TSS positions are 1-based CAGE peak summit coordinates on GRCh38. The plus and minus signs indicate the gene strand. ΔTSS is the absolute distance between the two dominant TSSs.

For each context, CATIG selected the peak with the highest median activity among peaks with a median ≥1 TPM and detection in ≥50% of matched libraries. Detected/total indicates how many matched libraries had ≥1 TPM at that peak. Libraries do not necessarily represent distinct donors.

*Abbreviations:* CAGE, cap analysis of gene expression; Chr., chromosome; ENCODE, Encyclopedia of DNA Elements; ID, identifier; TPM, tags per million; TSS, transcription start site; bp, base pairs.

**Supplementary Table S1B.** Overlap of selected CRISPRi guides between cell contexts at four representative human loci.

| Gene | Context A | Context B | ΔTSS (bp) | Window overlap (bp) | Selected guides (A/B) | Shared guides (n) | Jaccard index | Quota attainment (A/B, %) |
| --- | --- | --- | --- | --- | --- | --- | --- | --- |
| *MYO18A* | K562 (ENCODE) | GM12878 (ENCODE) | 39,997 | 0 | 1 / 1 | 0 | 0.00 | 25 / 25 |
| *MID1* | Renal epithelial cells | Renal glomerular endothelial cells | 43,651 | 0 | 4 / 4 | 0 | 0.00 | 100 / 100 |
| *HK1* | K562 (ENCODE) | Small airway epithelial cells | 3,026 | 0 | 2 / 4 | 0 | 0.00 | 50 / 100 |
| *NEDD9* | GM12878 (ENCODE) | Renal epithelial cells | 149,638 | 0 | 2 / 2 | 0 | 0.00 | 50 / 50 |

Four guides per gene were requested in each context using CATIG v2 (algorithm 0.9.0; reference release 2026.09-tss4), with annotation fallback disabled. The two values in each A/B entry correspond to contexts A and B, respectively. Quota attainment is the percentage of the four requested guides returned in each context.

ΔTSS is the absolute distance between the two dominant TSSs in Supplementary Table S1A. Window overlap is the number of bases shared by the two standard CRISPRi windows (−50 to +300 bp from each TSS, inclusive, in the direction of transcription).

Guides were shared if their 20-nt spacers were identical. The Jaccard index is the number of shared spacers divided by the number of distinct spacers across both sets.

*Abbreviations:* CRISPRi, CRISPR interference; ENCODE, Encyclopedia of DNA Elements; TSS, transcription start site; bp, base pairs; nt, nucleotides.
